# The Impact of Simvastatin Intervention on Gram-negative Infections

**DOI:** 10.64898/2026.12.21.775902

**Authors:** Ella Haracic, Paul J. Trim, Brynley J. Davies, Shailesh Bihari, Bart A. Eijkelkamp

**Affiliations:** College of Science and Engineering, Flinders University, Bedford Park, SA, Australia; College of Medicine and Public Health, Flinders University, Bedford Park, SA, Australia; Intensive Care Unit, Flinders Medical Centre, South Australia

## Abstract

Globally, the occurrence of Gram-negative infections is rising concurrently with alarming obesity rates. Yet, the interaction between widely prescribed simvastatin interventions to counteract the obesity-associated hyperlipemia and Gram-negative infections remains poorly understood. Here, for the first time, we investigated the impact of combined dietary and pharmacological modulation of host lipid metabolism during infection with *Acinetobacter baumannii* and *Klebsiella pneumoniae*, in a mouse model. Simvastatin supplementation resulted in minor increases in the bacterial burden and clinical scores, with more prominent effects observed during *K. pneumoniae* infection. Changes in total serum cholesterol were primarily driven by infection with the specific pathogens. *K. pneumoniae*-infected mice showed a significant increase in total serum cholesterol, which was positively correlated with the bacterial burden, but only in the non-simvastatin group. Infection also impaired hepatic lipid homeostasis, most notably resulting in pronounced hepatic lipid accumulation and liver damage in simvastatin-treated mice infected with *K. pneumoniae*. Collectively, simvastatin treatment exerted detrimental impacts during *K. pneumoniae* infection. The pathology and lipid metabolism following infection with *A. baumannii* was vastly distinct, and no major significant impacts by simvastatin were observed, in this model. This work advances our understanding of the pathogen-specific impacts of lipid modulating drugs during infection, highlighting the need for personalised interventions of hyper-lipidemic patients with sepsis.

## Introduction

Communicable diseases have continued to emerge as a major cause of global morbidity and mortality. Together, 33 bacterial pathogens were associated with an estimated 7.7 million deaths, representing 13.6% of all global deaths.^1^ Gram-negative pathogens such as *Acinetobacter baumannii* and *Klebsiella pneumoniae* have evolved to present substantial challenges in treatment due to excessive drug resistance, and are therefore consistently recognised as a critical priority for research and development.^2^ Previous work has highlighted that pathogen specificity significantly influences host metabolic responses.^3,4^ The increasing difficulty in treating these infections and the substantial burden on healthcare systems, underscores that we need a greater understanding of the host environment during bacterial pathogenesis.

Systemic lipid homeostasis is predominately regulated by the liver, which coordinates the uptake, synthesis, esterification, storage, and export of lipids.^5^ Excess hepatic fatty acids can be oxidised to generate energy via β-oxidation or are esterified to form triacylglycerols. The neutral lipids can be exported in lipoproteins to peripheral tissues or stored as hepatic lipid droplets. Hepatic lipid accumulation can result from highly caloric and fat-dense diets that exceed the liver’s capacity to oxidise fatty acids or export lipids as lipoproteins. Excessive hepatic lipid accumulation can result in non-alcoholic fatty liver disease, a predisposition for the development of cirrhosis. Lipid remodelling is an essential host metabolic response to infection that supports immune cell function, and facilities the availability of inflammatory and pro-resolving lipid mediators. Sepsis caused by *Escherichia coli* showed activation of peroxisome proliferator-activated receptor alpha (Pparα), the principle transcriptional regulator of hepatic fatty acid catabolism. Pparα activation is associated with the adaptive shift from glucose to fatty acid utilisation and in turn increased mortality upon infection in mice.^6^ However, in a murine model of polymicrobial sepsis, hepatic Pparα expression was downregulated, reducing β-oxidation and driving lipid accumulation and peroxidation in both the liver and kidney. Restoration of Pparα activity in this model demonstrated a reduction in lipotoxicity and mortality.^7^ Importantly, our limited understanding of host lipid remodelling in response to infections induced by diverse pathogens hampers our ability to delineate the heterogeneity observed in clinical scenarios.

A perturbed host lipid landscape, as shaped by diet, has been associated with a greater propensity to develop bacterial infections.^8–10^ Plasma fatty acids are partitioned as non-esterified fatty acids, triacylglycerols, phospholipids and cholesterol esters; all of which are influenced by dietary intake. Approximately half of plasma fatty acyl chains reside in triacylglycerols and 6% or less are non-esterified.^11^ The pools also differ in saturation; saturated fatty acids comprise 45 mol% of the non-esterified plasma fatty acyl pool, but only 16 mol% of the cholesteryl esters. The composition of plasma fatty acids shifts within days of dietary intake changes and stabilises within two weeks, whereas the adipose tissue composition is reflective of 2-3 years of dietary intake.^11^

High-density lipoprotein (HDL) modulates an anti-inflammatory response and is comprised of ∼50% protein, and ∼50% lipid. In contrast, low-density lipoprotein (LDL) can promote pro-inflammatory signalling and is comprised of ∼25% protein and ∼75% lipid (∼45% cholesterol, ∼20% phospholipids and ∼10% triacylglycerols). Hypercholesterolaemia, characterised by persistently elevated circulating cholesterol, is often associated with the Western-type diet, which is high in both fat and cholesterol.^12^ The accumulation of cholesterol within immune cells can promote chronic inflammation and atherosclerosis, inflammasome activation and myelopoiesis.^12,13^ Independently, plasma lipidomic profiling of septic patients revealed lipid remodelling and a decrease of lipids in circulation as compared to non-septic controls, alongside a shift in lipid composition. Within that profile, higher cholesteryl ester concentrations were associated with a lower odds ratio for 30-day mortality.^14^ The transport of cholesteryl esters within lipoproteins underscores the importance of restoring lipoprotein metabolism to support the host immune response. Consequently, distinct lipid baselines across populations are likely to influence the pathogen-specific lipid fluxes following infection and thus immune function.

Lipid modifying drugs, such as statins, are commonly prescribed to reduce high blood cholesterol levels. In 2018, approximately 173 million people used lipid-modifying agents and 146 million of those were prescribed statins.^15^ Statins inhibit 3-hydroxy-3-methylglutaryl-coenzyme A reductase (HMGCR), which catalyses the conversion of HMG-CoA to mevalonate, reducing endogenous cholesterol synthesis and depleting hepatic cholesterol. This fall in intracellular cholesterol is sensed in the endoplasmic reticulum and releases sterol regulatory element-binding protein 2 (SREBP2), encoded by *Srebf2*. SREBP2 is then processed to its active form and induces genes involved in cholesterol homeostasis, including HMGCR and the low-density lipoprotein receptor (LDLR). Increased LDLR expression on the hepatic cell surface facilitates removal of circulating LDL from the bloodstream, thereby lowering circulating cholesterol levels.^16,17^ Statins therefore alter both the quantity and handling of host cholesterol in a substantial fraction of the population, yet is this contributes to shaping the host response to Gram-negative infections remains unclear.

Statins have been previously shown varying effects upon infection.^18^ Interestingly, simvastatin intervention in obese mice (ob^-^/ob^-^) maintained on a high cholesterol diet conferred a protective benefit for *Streptococcus pneumoniae* D39x (serotype 2) infection, but presented a detrimental effect against the influenza A virus.^18^ In the present work, we aimed to investigate how simvastatin intervention influences *A. baumannii* and *K. pneumoniae* bacterial burden and the host’s lipid landscape during infection.

## Methods

### Animals and Experimental Design

All animals were sourced from Flinders University (Preclinical Services), and the experimental design was approved by the Flinders University Ethics Committee (AEC BIOMED6978 and AEC BIOMED9650). Four-week-old female C57BL/6 mice were fed a 21% high saturated fat diet that was enriched with 1.5% cholesterol for the duration of 4-weeks (SF24-025) (Specialty Feeds, Western Australia) (Figure S1). A subgroup of mice received a target dose of 20 mg.kg^-1^ simvastatin in their drinking water for the four-week period. Animals were maintained in conventional mouse cages with a 12-hour light and dark cycle, monitored daily, weighed twice a week, with diets and water provided *ad libitum*. At 8 weeks of age, a subgroup of mice was anaesthetised with 10 mg.kg^-1^ xylazine and 100 mg.kg^-1^ ketamine administered via intraperitoneal (IP) injection prior to intranasal challenge with 1.632 × 10^8^ CFU.mL^-1^ in PBS of *A. baumannii* strain AB5075_UW, or the PBS control only. For infection with *K. pneumoniae*, a subgroup of mice was challenged via IP injection with 7.6 × 10^4^ CFU.mL^-1^ in PBS of strain SGH10, or the equivalent volume of PBS as a control. Animals were humanely killed at 16 hours post-infection by carbon dioxide at a flow rate of 30% of the volume of the container per minute, and the removal of vital organs.

### Total Serum Cholesterol

Total serum cholesterol was quantified using a commercially available kit (MAK331, Sigma-Aldrich). Blood was collected from the inferior vena cava following CO_2_ asphyxiation of the animal. The fluorometric assay was conducted as per the manufacturer’s instructions.

### Lipid Extraction

Tissues were homogenised in 1 × PBS. A 50 μL fraction was added to a fresh microcentrifuge tube (SARSTEDT) containing 50 μL 1.5% NaCl to form the aqueous phase. Lipids from the liver, lung, adipose tissue, and brain were extracted using 1 mL of a solution containing chloroform and methanol (2:1; v.v^-1^). The samples were vortexed for 2 minutes and were left to incubate at room temperature for 10 minutes. A further 200 μL 1.5% NaCl solution was added to the samples, that were then vortexed for 1 minute. Samples were centrifuged at 6,000 × *g* for 5 minutes, and the organic phase was recovered and evaporated using nitrogen gas. Extracted lipids were stored at −20°C prior to subsequent analyses.^19^

### Fatty Acid Methyl Ester Analyses

Extracted lipids were resuspended in 400 μL of a chloroform and trimethylsulphonium hydroxide (TMSOH, in 100% MeOH) solution (1:1; v.v^-1^) to generate fatty acid methyl esters (FAMEs).^20^ An Agilent 7890A GC system with a 30-meter Agilent DB-FastFAME column (Agilent Technologies) was used to analyse samples. FAME peaks were identified using a F.A.M.E mix C4-C24 standard (Sigma Aldrich) on the Agilent MassHunter Qualitative Navigator software (Agilent Technologies).

### Total Lipid Quantitation

Total lipid quantification was achieved as previously described by our research group.^21^ Total lipid fractions extracted from lungs and livers were resuspended in 2:1 methanol and chloroform and 5 µL transferred to a silica gel plate 60 (Sigma-Aldrich). After the solvent evaporated (without chromatography), the plate was sprayed with 100 mg.mL^-1^ copper sulphate in 8% phosphoric acid and developed at 180°C for 3 minutes. The charred lipid spots were then digitised and subjected to densitometry using ImageJ. Pixel density was correlated to lipid concentration using a standard curve included on the same silica gel plate.

### Thin layer Chromatographic Separation and Densitometric Analysis of Non-Polar Lipid Classes

Total lipid fractions extracted from lungs and livers were resuspended in 2:1 methanol and chloroform and 4 µL transferred to a silica gel plate 60 (Sigma-Aldrich). After the solvent evaporated, the plate was transferred to a glass tank with a solvent system comprising of 80:20:1 hexane, diethyl ether, and acetic acid. Once the solvent system migrated to the top of the plate, the plate was removed from the tank and placed in an oven at 180°C for 30 seconds. The plate was then sprayed with 100 mg.mL^-1^ copper sulphate in 8% phosphoric acid and developed at 180°C for 3 minutes. The charred lipid bands were then digitised and subjected to densitometry using Image Lab 6.1 (Bio-Rad).

### Fluorescent Microscopy of Liver and Lung Tissue

Lung and liver tissues were fixed in 4% formaldehyde, dehydrated via washes in 30% sucrose and then embedded in a hydrogel matrix comprised of hydroxypropyl methylcellulose (HPMC) and polyvinylpyrrolidone (PVP) or optimal cutting temperature compound (OCT; Sakura).^22^ The frozen tissues were sectioned (10 µm) onto polyetherimide (PEI)-coated microscopy slides, using a cryostat (Leica). Samples were stained with 10 µg.mL^-1^ Nile red for 1.5 hours, washed in PBS for 5 minutes, and then further stained with DAPI for 20 minutes. Tissues were imaged on an Olympus AX70 fluorescent microscope using cellSens software and artificially coloured in ImageJ. Lipid droplet localisation in liver tissue was analysed in ImageJ by converting the image to binary and drawing a line (width = 150 pixels) from the portal triad to the central vein and the grey value was obtained relative to the distance (converted to percentage) via the Plot Profile tool.

### Haematoxylin and Eosin Staining of the Lung

Lung tissue was sectioned and mounted on PEI-coated slides as described above. Excess OCT was removed by rinsing in water. Samples were stained with haematoxylin for 40 seconds, differentiated in 1% acid alcohol solution for 5 seconds, blueing in lithium carbonate solution for 1 minute and then counterstained with eosin for 10 seconds. Samples were washed under running water for 1 minute between each step. Samples were dehydrated in ethanol, cleared in xylene, and coverslipped with DEPEX mounting medium. A VS200 Slide Scanner (Olympus) was used for imaging.

### Transcriptional Analyses of the Liver via Real Time Quantitative Polymerase Chain Reaction (qRT-PCR)

Sections of excised livers were stored in RNA*later* Stabilization Solution (Invitrogen) at −80°C. Snippets of liver tissue were homogenised in TRIzol (ThermoFisher Scientific) and chloroform to allow for phase separation. Resuspended RNA was extracted using the RNeasy Mini Kit (Qiagen) and treated with DNase I (Qiagen). The GoTaq^®^ q1-step RT-qPCR kit (Promega) and the CFX Opus 96 (BioRad) were used to perform transcriptional analysis in which gene expression was normalised to the *Actb* housekeeping gene using the 2^-ΔΔCt^ method. Oligonucleotide sequences available in Table S1.

### Statistical Analyses

Hepatic transcript score (PC1) was derived from *Hmgcr*, *Ldlr*, *Srebf2*, *Cyp7a1*, *Abca1*, *Apoe*, *Npc1*, *Nr1h3*, *Nr0b2* and *Pparα* gene expression quantified by qRT-PCR. Values were log_10_ transformed; animals with fewer than seven of the ten transcripts detected were excluded and were replaced with the median for that transcript. Data were auto scaled such that all gene candidates contributed equally to principal component analysis performed on MetaboAnalyst. PC1 accounted for 59.3% of total variance (PC2, 13.7%).

## Results

Animals were provided a diet enriched with 21% ghee fat and 1.5% cholesterol for 4 weeks (Figure 1A). Lipids with saturated fatty acids dominated unsaturated species at a ratio of 1.26 to 1, with very few polyunsaturated fatty acids (0.60% of the total diet) (Figure S1). Administration of simvastatin via drinking water did not influence total body weight, as mice from both groups were approximately 19 grams on average after the 4-week dietary intervention period (Figure 1B). In addition, transcription of primary cholesterol biosynthesis and uptake genes, *Srebf2* and *Nr1h3*, remained stable (Figures 1C & D). Total serum cholesterol was marginally, but significantly, reduced in simvastatin-treated mice compared to the controls, with the serum containing on average 42.6 mg.dL^-1^ compared to 50.3 mg.dL^-1^ cholesterol, respectively (Figure 1E). While the absolute total serum cholesterol concentrations in mice are substantially lower than observed in adult humans consuming balanced (∼ 150 – 199 mg.dL^-1^) or high fat diets (∼ 220 – 280 mg.dL^-1^),^17^ the 15.3% relative reduction achieved in our simvastatin-treated mice is comparable to the ∼ 16% reduction typically observed in humans on simvastatin treatment.^23^

**Figure 1:**
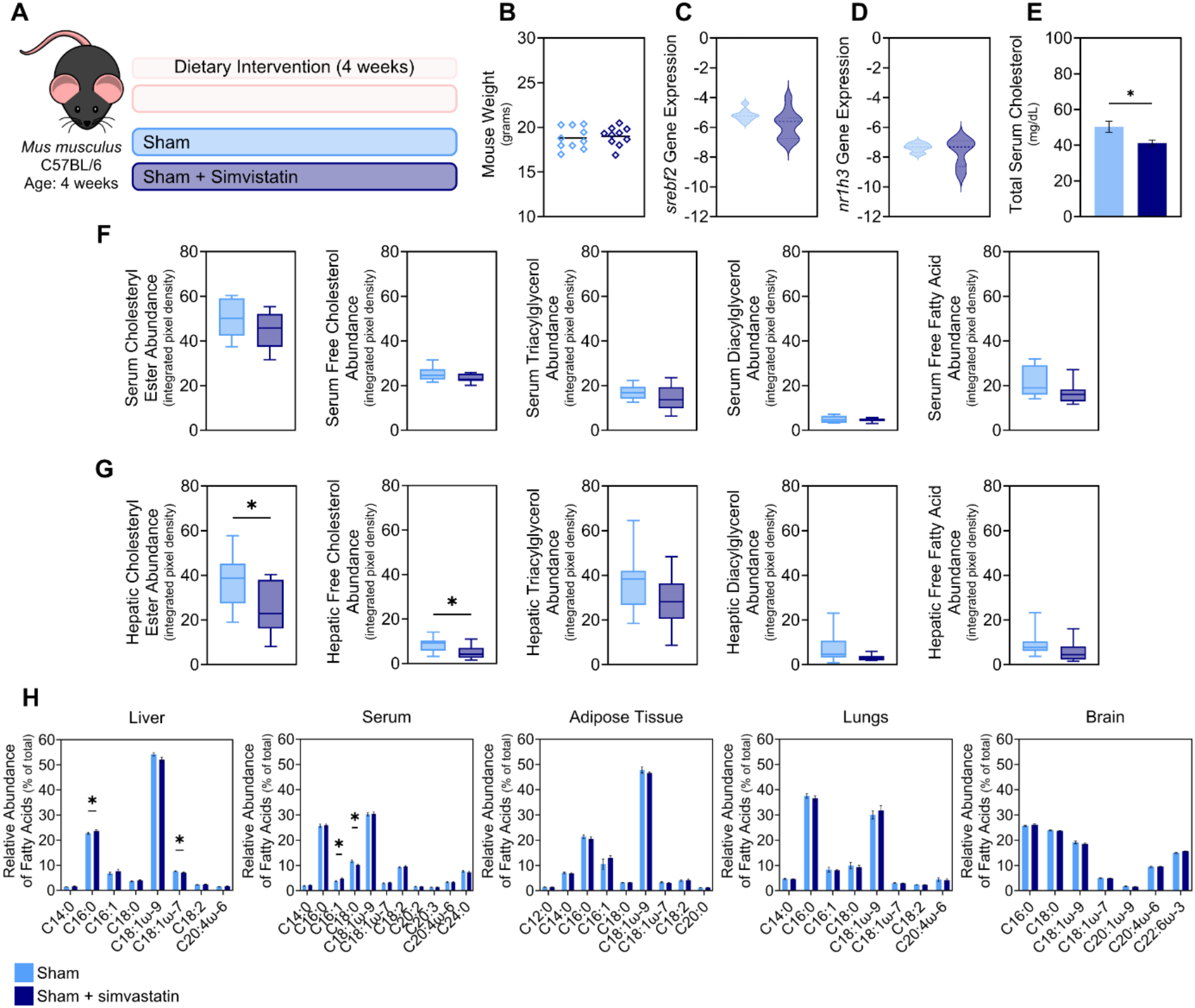
Baseline parameters for uninfected mice with and without simvastatin intervention. **(A)** Timeline of the model; female C57BL/6, starting at 4 weeks of age. Dietary and simvastatin intervention duration is 4 weeks. **(B)** The weight of mice after 4 weeks intervention. **(C-D)** Hepatic gene expression of **(C)** *Srebf2* and **(D)** *Nr1h3*. **(E)** Total cholesterol in serum as determined using a commercial kit. **(F-G)** The abundance of cholesterol esters, triacylglycerol (TAG), free fatty acid (FFA), free cholesterol (FC) and diacylglycerol (DAG) in **(F)** the serum and **(G)** the liver, as determined by thin layer chromatography **(H)** The relative abundance fatty acids detected via GC-MS in the liver, serum, adipose tissue, lungs and brain. **(B-H)** Graphs are representative of the mean (±SEM) from at least seven biological replicates. Statistical analyses were performed using a two-tailed Welch’s t-test (* = p < 0.05).

The abundance of five specific lipid classes in the serum and liver tissues was assessed in greater detail. Although total cholesterol levels were lower following simvastatin intervention, free and cholesterol ester abundances were not significantly affected as independent species in the serum (Figure 1F). The abundance of serum triacylglycerols, diacylglycerols and free fatty acids also remained unchanged in the simvastatin *vs* non-simvastatin group (Figure 1F). In contrast, hepatic cholesterol esters reduced in animals receiving simvastatin (p = 0.0444), as well as free cholesterol (p = 0.0198) (Figure 1G). Hepatic triacylglycerol, diacylglycerol and free fatty acid abundances show a decreasing trend in the simvastatin group, however, this observation is not of statistical significance (Figure 1G).

Fatty acid methyl esters (FAMEs) from distinct niches were analysed via GC-MS. In the liver, a slight decrease was observed in C18:1ω-7 in simvastatin-treated mice compared to controls, which appeared to be compensated for by an increase in C16:0 (Figure 1H). A somewhat inversed pattern was observed in the serum, with a slight reduction of C18:0 and increase in C16:1 in simvastatin-treated mice compared to controls (Figure 1H). Statin intervention lowered the relative abundance of saturated fatty acids in serum, as the saturated to unsaturated FAMEs for mice without and with simvastatin administration was 1.56 and 1.46, respectively. The FAME analyses across other niches (adipose tissue, lungs and brains) demonstrated vastly distinct compositions, but none of these were affected by simvastatin administration (Figure 1H).

Subsequent to the four-week dietary and simvastatin interventions, mice were subjected to infection with either *A. baumannii* or *K. pneumoniae*; delivered intranasally or via intraperitoneal injection, respectively (Figure 2A). Both infection models are well-established and yield robust and reproducible systemic infections.^19,20,24^ Despite the distinct routes of infection, all animals demonstrated colonisation with these respective pathogens in the lungs, nasopharynx, blood and liver within 24 hours post infection (Figure 2B & C). Interestingly, the pleural lavage and adipose tissue were exclusively colonised by *K. pneumoniae*, whereas the BAL was colonised only in the *A. baumannii*-infected mice (Figure 2B & C). Bacterial colonisation of distinct niches did not differ with or without simvastatin intervention in *A. baumannii* infected mice (Figure 2B). The simvastatin group of *K. pneumoniae*-infected mice demonstrated a significant increase in the mean infection burden (colonisation across all niches) and a trending increase in the liver (Figure 2C).

**Figure 2:**
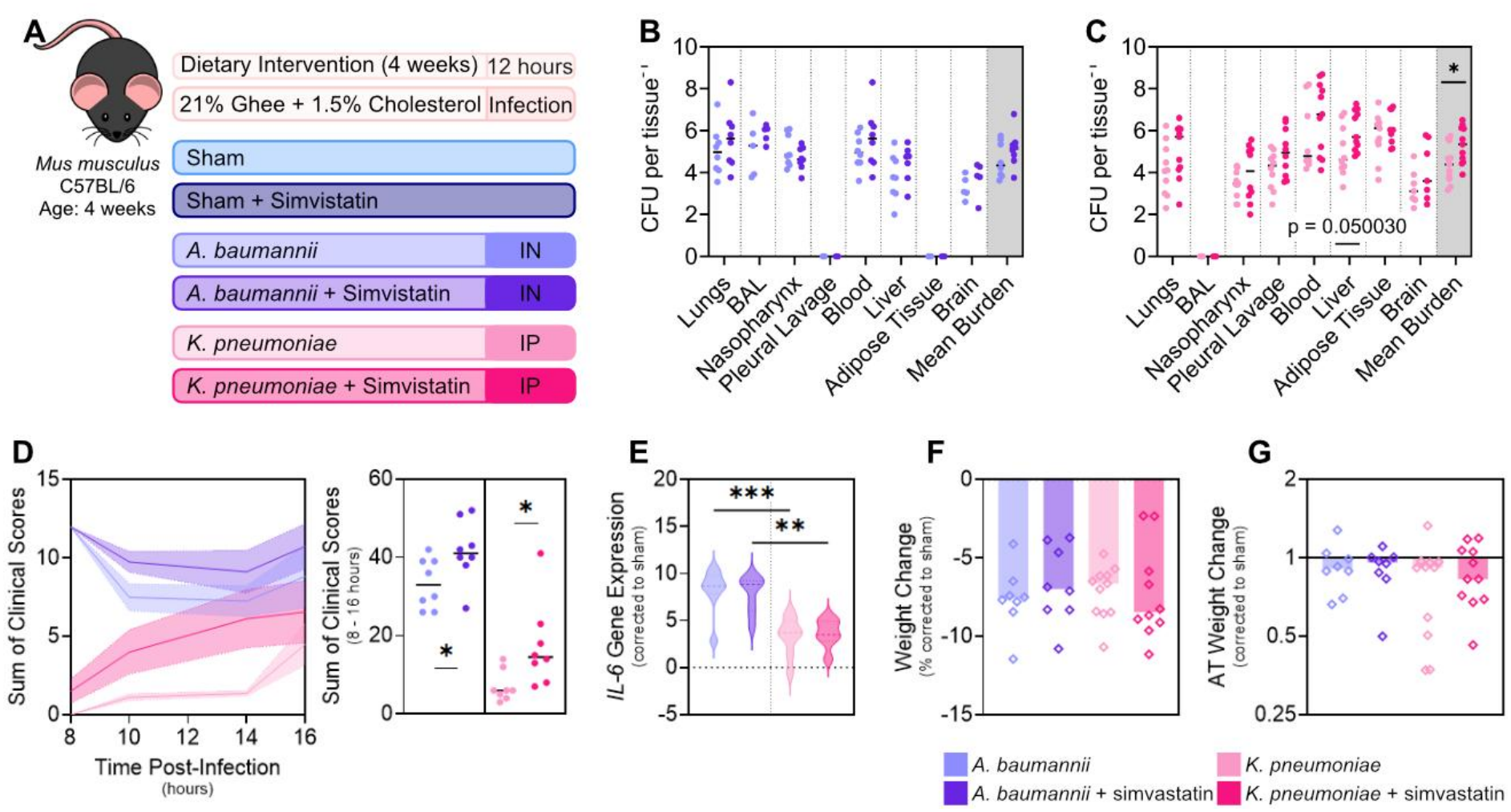
The influence of simvastatin intervention on *Acinetobacter baumannii* and *Klebsiella pneumoniae* infection. **(A)** Four-week dietary and simvastatin intervention timeline for sham (n = 11), sham + simvastatin (n = 11), *A. baumannii* infected (n = 8), *A. baumannii* infected + simvastatin (n = 8), (n = 11) and *K. pneumoniae* infected + simvastatin (n = 11). **(B-C)** The colony forming units (CFU.mL^-1^) in the lungs, BAL, nasopharynx, pleural lavage, blood, liver, and adipose tissue from mice infected with **(B)** *A. baumannii* and **(C)** *K. pneumoniae*. **(D)** The sum of clinical scores (Figure S2) over time and the cumulative clinical score over the infection period. **(E)** *Il-6* gene expression from hepatic RNA, corrected against sham mice. **(F)** The weights of mice before humane killing, corrected to sham mice per group to derive the percentage weight change upon infection. **(G)** The weight of extracted gonadal adipose tissue corrected to sham mice per group, with fatty acid profiles presented in Figure S3. **(B-G)** Statistical analyses were performed using an ordinary one-way ANOVA with Sidak post hoc test (E, F & G) or two-tailed Welch’s *t*-test (B, C & D). * = p < 0.05; ** = p < 0.01; *** = p < 0.001.

Mice were clinically scored based on labour of breathing, ruffled coat, sunken eyes, posture, and movement. A clinical phenotype consistent with systemic inflammatory shock (compromised breathing, posture, and movement, but no changes in the coat or eyes) was observed in all mice infected with *A. baumannii* within 8-hours post infection (Figure 2D and Figure S2A-B). *K. pneumoniae* mice administered simvastatin consistently trended with elevated clinical scores, with a statistically significant difference observed at 12-hours post infection (p = 0.0384) (Figure S2B). The sum of all clinical scores over the latter 8-hours of infection showed significant increases in simvastatin-treated mice for both *A. baumannii* and *K. pneumoniae* infections (Figure 2D). The heightened *IL-6* gene expression in the livers of mice infected with *A. baumannii vs K. pneumoniae* cannot be explained by their relative colonisation potential in this niche, but may instead corroborate with the inflammatory shock observed post *A. baumannii* infection (Figure 2E).

Decreases in total body mass as a result of infection did not vary between the four groups, with 7.2% loss on average, compared to sham controls (Figure 2F). Since gonadal adipose tissue can be a major contributor to overall animal wasting following infection,^6,24^ we specifically quantified this in the model applied in this study. However, no significant changes were observed following infection with either pathogen (Figure 2G), which is consistent with the high level of saturated fat dampening this means of fatty acid liberation.^25^ *A. baumannii*-infected mice showed a more dramatic increase in adipose C16:1 and concomitant decrease in C16:0, when compared to simvastatin-treated mice infected with this pathogen (Figure S3A). The fatty acid profiles were highly variable following *K. pneumoniae* infection, but this was not correlated with the variation seen in adipose tissue weight changes following infection (Figure S3B and 2G). The study of fatty acids in the brain showed similar profiles changes, with impacts restricted by simvastatin treatment during *A. baumannii* infection, and no notable changes in response to infection with *K. pneumoniae* (Figure S3C & D).

Significant differences were observed in the relative abundance of C14:0, C16:1, C18:0, C20:2 and C24:0 in the serum of *A. baumannii*-infected animals with *vs* without simvastatin intervention (Figure 3A). In the serum of *K. pneumoniae* infected mice, simvastatin treatment resulted in more modest changes, and only in C16:0 and C20:2 (Figure 3B). The C20:2 shift following infection was inversely responsive, as *K. pneumoniae*-infected animals with simvastatin treatment showed a decrease, and infected animals without simvastatin an increase (Figure 3B). Of note, the overall abundance of this fatty acid is low in blood serum (1.67%), and thus the biological impacts of such changes may be modest. The ratios of saturated to unsaturated fatty acids in the blood sera of infected mice without and with simvastatin intervention were 1.35 and 1.26, respectively following *A. baumannii* infection, and 1.67 and 1.50, respectively following *K. pneumoniae* infection (Figures 3A & B). Hence, cholesterol modulation therapy may have systemic impacts on fatty acid speciation, but parallels between changes in different host niches could not be established. We then assessed total serum cholesterol levels following infection. Interestingly, opposing responses were induced by the two pathogens, in which *A. baumannii* infection resulted in a decrease and *K. pneumoniae* in an increase in total serum cholesterol upon infection (Figures 3C). These changes were conserved in the infected animals subjected to simvastatin intervention. Further, serum lipids speciation supported these findings, as cholesterol ester levels reduced upon infection with *A. baumannii*, but not *K. pneumoniae*, with similar changes seen for free cholesterol levels (Figure 3D). Again, simvastatin intervention did not significantly influence the infection-responsiveness in these two distinct forms of circulating cholesterol (Figure 3D). The abundance of triacylglycerols and diacylglycerols reduced only marginally among all four infected groups, and free fatty acids levels were not susceptible to infection or drug intervention (Figure 3D).

**Figure 3:**
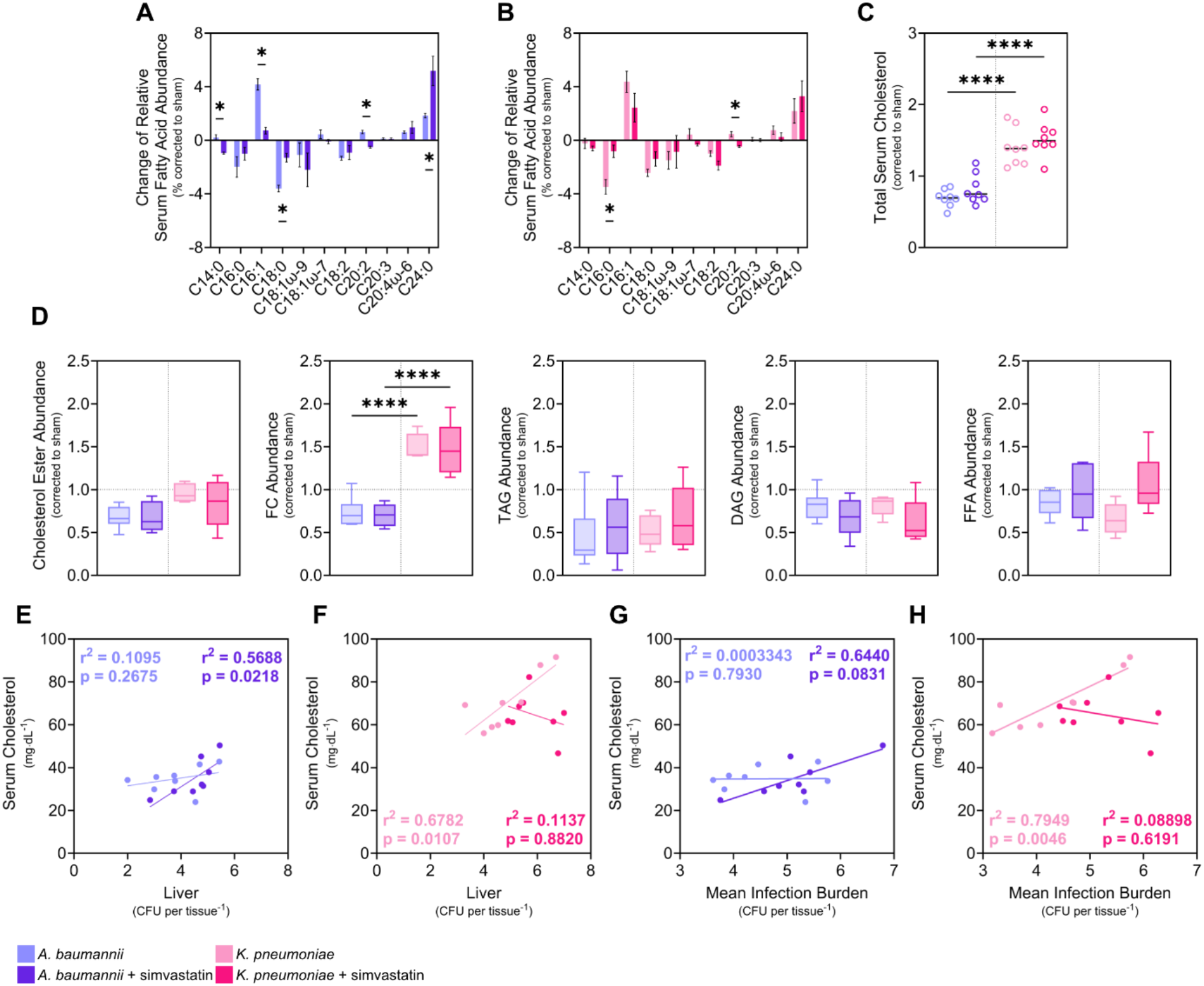
Changes in fatty acids and lipids in the serum of mice infected with *A. baumannii* and *K. pneumoniae.* **(A-B)** The relative abundance of fatty acids extracted from the serum in **(A)** *A. baumannii* and **(B)** *K. pneumoniae* infected mice. **(C)** The total serum cholesterol of mice infected with *A. baumannii* or *K. pneumoniae* corrected to sham-infected mice as measured using a commercial kit. **(E)** The abundance of cholesterol ester (CE), free cholesterol (FC), triacylglycerols (TAG), diacylglycerols (DAG) and free fatty acids (FFA) extracted from the serum and analysed by thin layer chromatography. **(F-G)** The correlation between total serum cholesterol (mg.dL^-1^) and liver colonisation (CFU.tissue^-1^) was assessed for **(F)** *A. baumannii* and **(G)** *K. pneumoniae*. **(H-I)** The correlation between total serum cholesterol (mg.dL^-1^) and the mean colonisation of all niches (CFU.mL^-1^) was assessed for **(H)** *A. baumannii* and **(I)** *K. pneumoniae*. Statistical analyses were performed using either multiple *t*-tests (A & B), one-way ANOVA with Sidak post hoc test (C & D) or two-tailed non-parametric Spearman’s correlation test (E-H). * = p < 0.05 and **** = p < 0.0001. Data represent the mean (±SEM) of at least seven biological replicates.

Considering the colonisation of mice within a group differed by up to 4 orders of magnitude for some niches (Figure 2B-C), we assessed the correlation between colonisation and serum cholesterol levels, per animal. This identified consistent correlations between serum cholesterol and liver colonisation (r^2^ = 0.68, p = 0.0107), or the mean infection burden (r^2^ = 0.79, p = 0.0046), in *K. pneumoniae*-infected animals (Figures 3E - H). This may reflect a coordinated response to such infection, which, interestingly, was not replicated in the simvastatin-treated animals infected with *K. pneumoniae*, or in animals infected with *A. baumannii* (with or without simvastatin).

Since the liver plays a central role in lipid modulation, we assessed various hepatic lipid parameters in greater detail. First, specific lipid class assessments showed that cholesteryl ester abundances decreased upon infection with *K. pneumoniae*, but exclusively in animals that did not receive simvastatin (Figure 4A). The most prominent differences were observed in hepatic free cholesterol levels. This specific lipid decreased in three of the infected animal groups, but, strikingly, increased in simvastatin-treated mice with *K. pneumoniae* infections (Figure 4A). Further, the reduction in free cholesterol was significantly more dramatic following *A. baumannii* infection as compared to *K. pneumoniae* infection. Hepatic triacylglycerol and diacylglycerol abundances decreased upon infection, with the latter to a reduced magnitude in simvastatin-treated mice (Figure 4A). The free fatty acid abundances were also different between *A. baumannii*- and *K. pneumoniae*-infected mice, with simvastatin intervention playing no notable role. Unlike the analyses of serum lipids, the effects of simvastatin intervention were overall readily discernible in the liver, with the impacts being more profound during *K. pneumoniae* infection.

**Figure 4:**
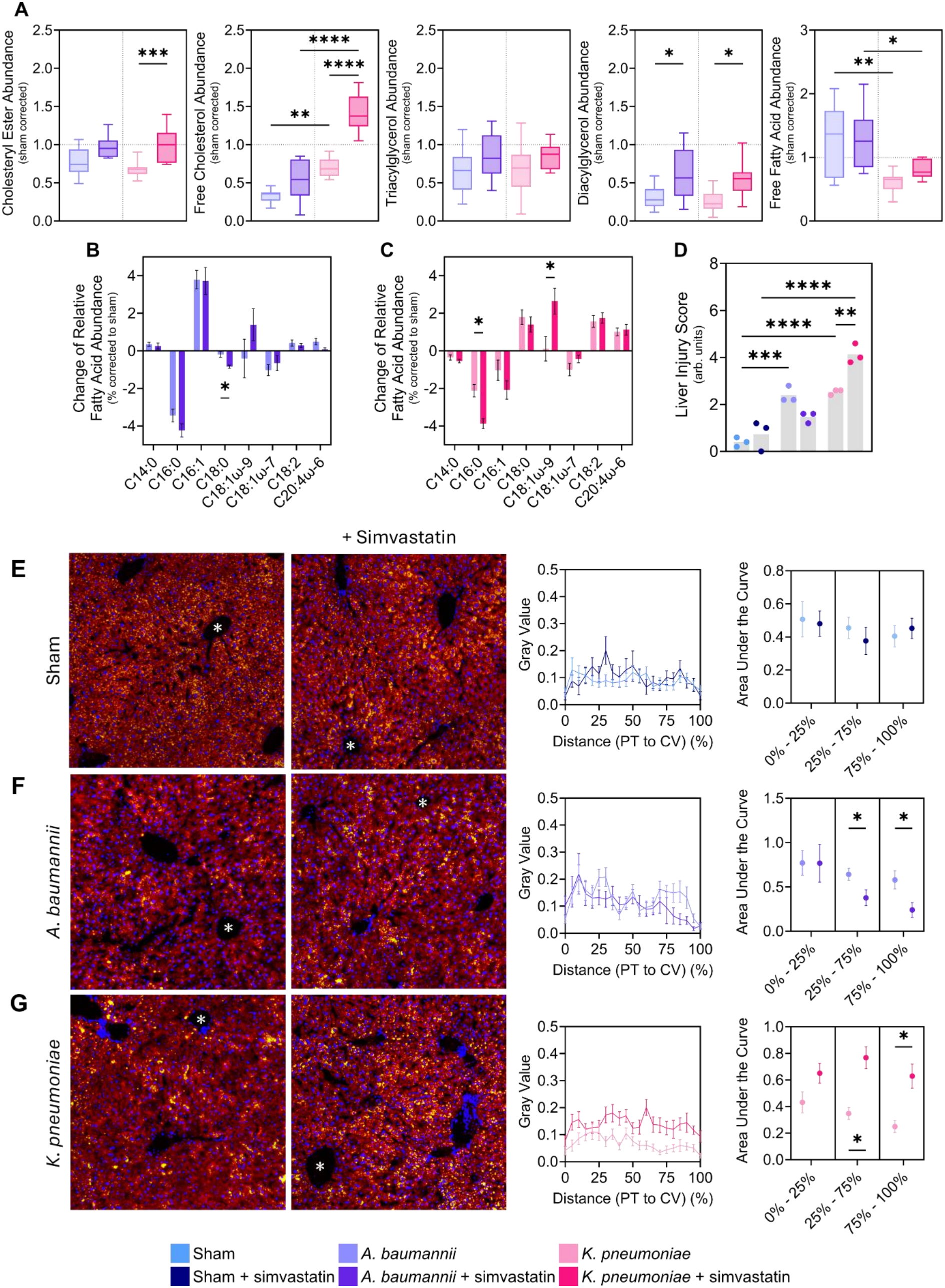
The impact simvastatin intervention on hepatic lipid abundance and speciation during *Acinetobacter baumannii* or *Klebsiella pneumoniae* infection. **(A)** The proportion of distinct lipid species extracted from the liver and the abundance ascertained via densitometry of a TLC plate. Statistical analyses were performed using a one-way ANOVA with Sidak post-hoc test (*= p < 0.05; ** = p < 0.01; *** = p < 0.001 and **** = p < 0.0001). **(B-C)** The relative abundance of hepatic fatty acids in (B) *A. baumannii* and (C) *K. pneumoniae* infected mice. Statistical analysis was performed using multiple unpaired t-tests (*= p < 0.05). **(D)** Liver injury was scored via blinded analyses of H&E-stained sections and are based on necrosis, and cellular infiltration as detailed in Figure S4. Statistical analyses were performed using a one-way ANOVA with Sidak post-hoc test (*= p < 0.05; ** = p < 0.01; *** = p < 0.001 and **** = p < 0.0001). **(E-G)** Spatial segregation of lipid droplet in liver tissue stained with Nile red and DAPI (sectioned at 5 µm). Images were visualised using a Slide Scanner VS2000 and false coloured using ImageJ (FIJI). The asterisks denote the central vein. ImageJ analyses of lipid droplets located from the portal triad (PT) to central vein (CV). Results are representative of six technical replicates for at least two biological replicates per group. The area under the curve from ImageJ analyses derived from the grey value from the portal triad to central vein for **(E)** sham mice and sham mice administered simvastatin, (F) *A. baumannii* infected mice with(out) simvastatin and (G) *K. pneumoniae* infected mice with(out) simvastatin. Statistical analyses were performed using a two-tailed Welch’s t-test (* = p < 0.05).

Although simvastatin independently exerted minimal impact on the hepatic fatty acid distributions in uninfected animals (Figure 1H), these balances can be susceptible to changes during infection.^19,20^ Upon infection with *A. baumannii*, mice showed a decrease in C16:0 and a concurrent increase in C16:1, which was consistent with or without simvastatins (Figure 4B). Only a relatively small difference between the groups was seen in the C18:0 change. In line with pathogen-specific redistributions in lipid classes, the fatty acid profile changes following infection with *K. pneumoniae* were distinct to those observed following *A. baumannii* infection. Further, the magnitude of change was more dramatic (*i.e.* decreased C16:0 and increased C18:n-9) in infected animals with simvastatin intervention (Figure 4C).

Liver injury was scored in haematoxylin and eosin-stained sections, identifying necrosis, as well as portal and lobular infiltration (Figure 4D and S4). Necrosis is indicative of hepatocyte apoptosis that was identified by bands of collapsed tissue connecting the portal triad to central vein, or adjacent portal triads. Portal or lobular infiltration is the accumulation of inflammatory cells in the portal triad or throughout the hepatic lobules, respectively. The sum of these scores revealed that infection with either *A. baumannii* or *K. pneumoniae* significantly increased the total liver damage (Figure 4D). Although infection with either pathogen had similar effects on the liver, the impacts of simvastatin were inversed, with an exacerbated response to *K. pneumoniae*, but a milder effect during infection with *A. baumannii*.

Liver lobules can have significant spatially segregated functionality as blood flows from the portal triad towards the central vein, and bile in the inversed direction. Here we assessed hepatic lipid droplets in lobular cross sections using Nile red staining and microscopy. The livers of uninfected animals did not show differences in lipid droplet zonation or total accumulation as a result of simvastatin treatment (Figure 4E). *A. baumannii*-infected mice subjected to simvastatin showed lower lipid droplet intensities in the pericentral zone when compared to those not subjected to simvastatin (Figure 4F). In contrast, simvastatin-treated *K. pneumoniae* mice showed significant accumulation of lipid droplets compared to mice that did not receive this lipid modulator. Interestingly, lipid droplets were relatively evenly distributed throughout the midzonal and periportal zones in *K. pneumoniae*-infected mice (Figure 4G).

To ascertain the molecular basis of the changes in hepatic lipids and fatty acids following infection, and the impacts of simvastatin treatment, we profiled the expression of ten gene candidates in lipid homeostasis, but with a focus on those involved in balancing cholesterol levels (Figure 5A). Principle component analysis (PCA) revealed that infection was the primary contributor to changes in hepatic lipid metabolism (PC1), followed by the infectious agent (PC2) (Figure 5B). The PCA also suggested that simvastatin treatment resulted in a distinct divergence from the uninfected baseline (PC1) following *K. pneumoniae* infection.

**Figure 5:**
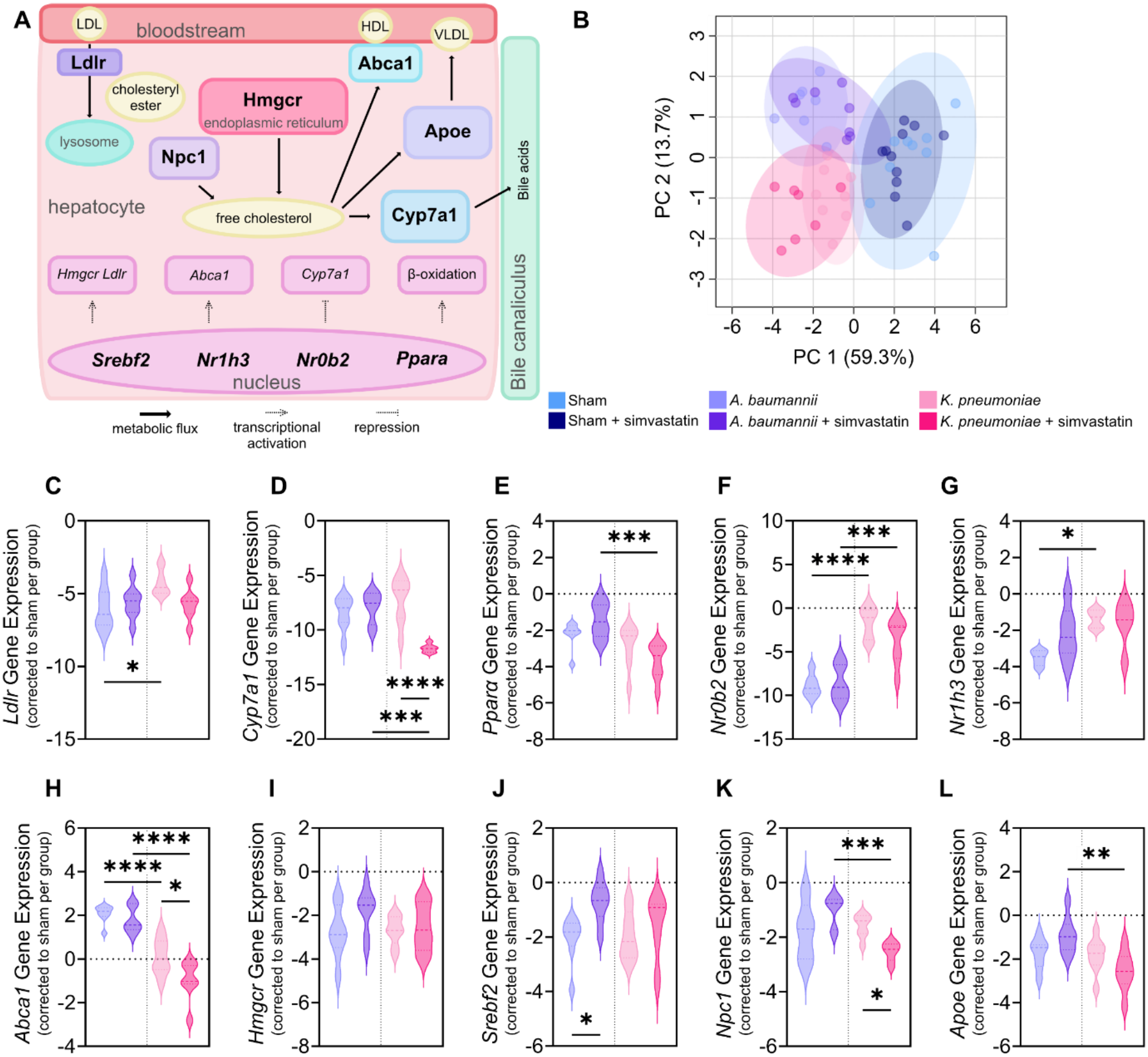
The influence of simvastatin on the hepatic transcription profile in *Acinetobacter baumannii* or *Klebsiella pneumoniae* infection. **(A)** Schematic depicting hepatic metabolism. **(B)** Principal component analysis of hepatic lipid metabolism gene candidates. **(C-L)** Gene expression from hepatic RNA for *A. baumannii* infected mice, *A. baumannii* infected mice administered simvastatin, *K. pneumoniae* infected mice and *K. pneumoniae* infected mice administered simvastatin. Gene candidates include (C) *Ldlr*, (D) *Cyp7a1*, (E) *Pparα*, (F) *Nr0b2*, (G) *Nr1h3*, (H) *Abca1*, (I) *Hmgcr*, (J) *Srebf2*, (K) *Npc1* and (L) *Apoe*. Statistical analyses were performed using a one-way ANOVA with Sidak post hoc test. * = p < 0.05; ** = p < 0.01; *** = p < 0.001 and **** = p < 0.0001. Data represent the mean (±SEM) of at least seven biological replicates.

Infection resulted in the downregulation of *Ldlr* (LDL receptor), *Cyp7a1* (cholesterol - bile acid homeostasis) and *Pparα* (master lipid regulator), irrespective of the infectious agent (Figures 5C - E). Infection with *A. baumannii* resulted in more pronounced repression of the *Nr0b2* and *Nr1h3* regulators, relative to the impacts of *K. pneumoniae* infection (Figures 5F & C). However, this did not directly translate to diverse impacts on their regulatory targets, *Cyp7a1* and *Abca1*, respectively (Figures 5 H & I). We observed a greater than 50% reduction in hepatic free cholesterol following *A. baumannii* infection, which was less dramatic in the livers of animals infected with *K. pneumoniae*. Instead of cholesterol uptake or its conversation into bile acids as the main drivers of free cholesterol maintenance during infection, efflux could contribute. Specifically, the expression of *Abca1* was activated only following infection with *A. baumannii* (Figure 5H).

The impacts of simvastatin on the gene expression of its direct target, 3-hydroxy-3-methylglutaryl-CoA reductase (*Hmgcr*), were minimal (Figure 5I). Further, simvastatin treatment exerted a mild dampening effected on the repression of *Srebf2* (sterol sensing master regulator, including *Hmgcr*) and only during infection with *A. baumannii* (Figure 5J). Consistent with lipid profiling of livers, simvastatin had more dramatic impacts on the gene expression in animals infected with *K. pneumoniae*. Specifically, *Ldlr*, *Cyp7a1*, *Abca1* and *Npc1* were repressed more dramatically in the simvastatin-treated groups of *K. pneumoniae* infected animals (Figures 5C, D, H & K). As an example, the transcriptional repression of *Ldlr* was significantly greater in mice infected with *A. baumannii* as compared to mice infected with *K. pneumoniae* (Figure 5C). However, since simvastatin initiated opposing impacts in the *A. baumannii vs K. pneumoniae* infected livers, *Ldlr* repression was comparable in those groups (Figure 5C). The opposing, or asynchronous, impacts of simvastatin treatment during infection with the two distinct pathogens affected various genes. In mice subjected to simvastatin, lower expression levels of *Cyp7a1*, *Pparα*, *Nr0b2*, *Abca1*, *Npc1* and *Apoe* were seen in *K. pneumoniae* infected tissues as compared the *A. baumannii* infected animals, differences not necessarily observed in the absence of simvastatin (Figures 5D, E, F, H, K & L).

The transcriptional profiles of primary free cholesterol processing systems aligned with our quantitation of hepatic free cholesterol levels (Figure 3A). The strong repression of free cholesterol processing into either bile salts (*Cyp7a1*), Apolipoprotein E (*Apoe*) or via its efflux (*Abca1*) may support the significant accumulation of free cholesterol in the liver, whereas the upregulation of *Abca1* in *A. baumannii*-infected liver indeed could deplete the tissue of this sterol species (Figures 5D, E & H).

Enhanced hepatic lipid retention as observed in the spatial lipid droplet studies of liver tissue may involve storage lipids other than sterols. For example, the peroxisome proliferator-activated receptor alpha (*Pparα*) was found to be downregulated in response to infection, again most dramatically in *K. pneumoniae*-infected mice with simvastatin treatment (Figure 5E). Repression of *Pparα* would lead to reduced fatty acid β-oxidation and lipid catabolism; indeed the *K. pneumoniae*-infected mice subjected to simvastatin had elevated lipids across the liver nodules (Figure 3G). The contribution of LXRα (*Nr1h3*) to inflammatory signalling could suggest that lower expression alters hepatic inflammation, and its reduced expression following *A. baumannii* infection coincided with greater *Il-6* expression reported above. However, these immune-modulatory interconnections require further study, as hepatic infiltration scores were similar between infection with either pathogen.

Overall, simvastatins exerted pathogen-specific effects on hepatic lipid metabolism, with a substantially greater impact of this therapeutic intervention on cholesterol homeostasis and catabolic pathways during *K. pneumoniae* infection, than during *A. baumannii* infection.

This study has identified pathogen-specific lipid modulation in the blood and in the liver, with the latter also being influenced by simvastatin treatment. We then sought to understand lipid reorganisation in the lung upon infection. Sectioned tissues were subjected to desorption electrospray ionisation -mass spectrometry (DESI-MS). Lipids containing both ω-3 (PC: 38:6 and PC 38:5) and ω-6 (PC 36:4 and PC 40:7) PUFA tails were detected at the bronchiolar epithelia (Figure 6A). The spatial association was mildly stronger in the *A. baumannii*-infected mouse lungs, possibly due to this representing the primary site of bacterial challenge in this model. Although infection only induced relatively minimal changes in lung fatty acids, this included an increase in the PUFA C20:4ω-6 in the *A. baumannii*-infected tissues, but not following infection with *K. pneumoniae* (Figures 6B and C). The enrichment of lipids in the bronchiolar lining could also be visualised by Nile red staining, with no major differences between any of the six groups (Figure 6D). The presence of adipocytes, consistently located in the area between bronchioles and blood vessels, were detected in all mice, irrespective of infection, pathogen or simvastatin treatment (Figure 6A). Accordingly, the total lipid loading of homogenised tissues was similar across all groups (Figure 6E).

**Figure 6:**
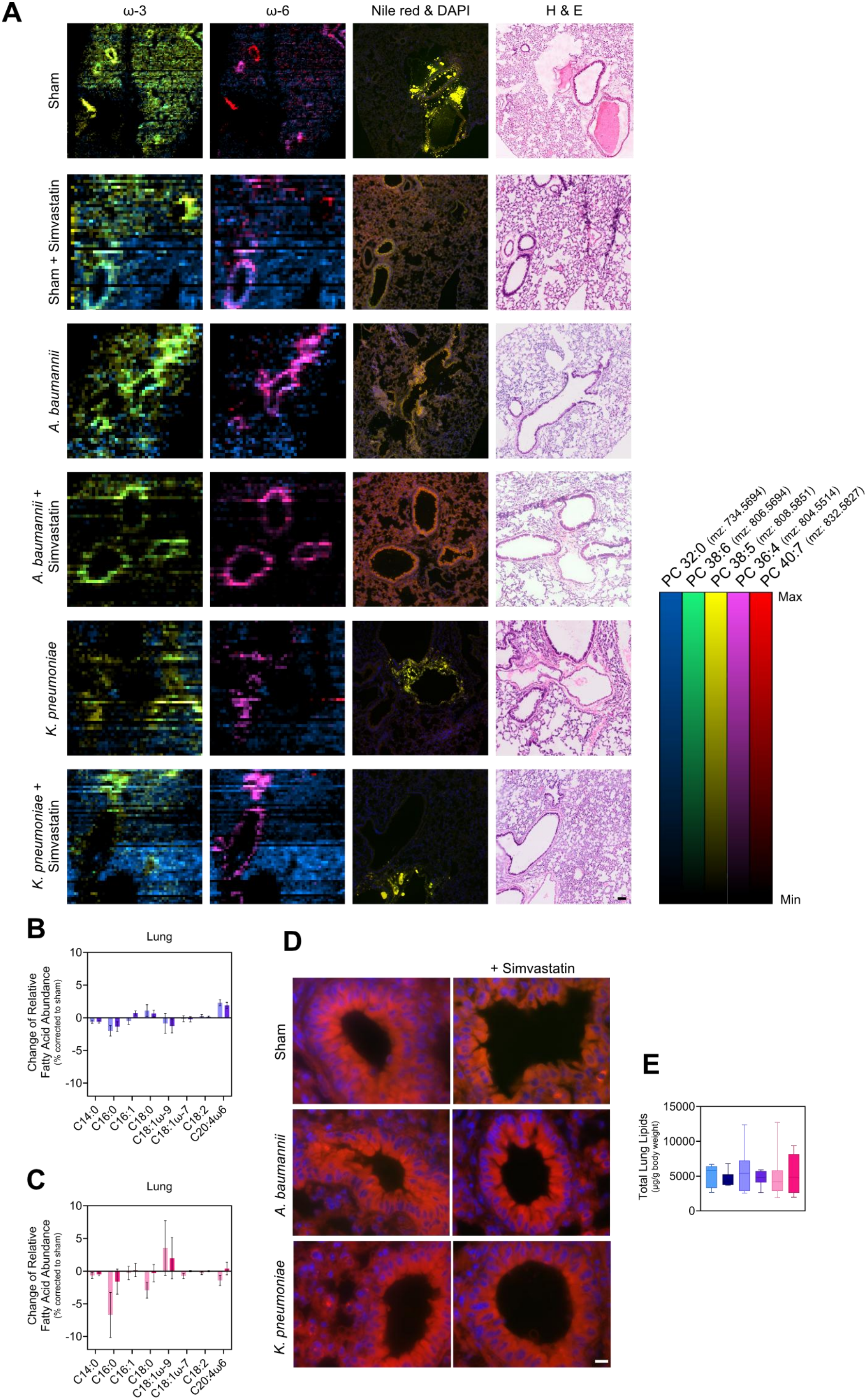
Changes in spatial lipid segregation and the total fatty acid pool upon infection with *A. baumannii* or *K. pneumoniae*. **(A)** Lungs (5 μm) subjected to desorption electrospray ionisation - mass spectrometry (DESI-MS), Nile red and DAPI visualised using an Olympus AX70 fluorescent microscope and false coloured using ImageJ, H&E-stained tissue visualised using a slide scanner VS200. Scalebar = 100 μm. A representative image of three biological replicates is shown. Pulmonary adipose deposits were seen in all groups, but may not be presented in the image shown here. **(B-C)** The relative abundance of fatty acids extracted from the lung in **(B)** *A. baumannii* or **(C)** *K. pneumoniae* infected mice. **(D)** Lungs (5 μm) stained with Nile red and DAPI, imaged at 100x magnification. Scalebar = 50 μm. **(E)** The abundance of pulmonary lipids relative to weight of lung. Data are representative of at least eight biological replicates. Graphs are representative of the mean (±SEM). Statistical analyses were performed using multiple unpaired t-tests (B & C) or one-way ANOVA with Sidak post hoc test (E).

## Discussion

This study sought to expand upon the body of knowledge regarding the impact of bacterial infection on host lipid homeostasis, the pathogen-specific nature of lipid changes and how dietary or therapeutic intervention can influence host lipid homeostasis during infection and consequently, the burden of disease. Previously, simvastatin was shown to be of protective benefit in influenza A infection, and to be harmful in *S. pneumoniae* infection resulting in significantly reduced survival outcomes.^18^ In the present work, *K. pneumoniae* showed consistently worsened clinical presentations when treated with simvastatin. In part, this could be correlated with both a more dramatic dyslipidemic response in the liver and elevated *K. pneumoniae* colonisation. Given the limited timeframe of dietary intervention (4 weeks), the relatively low dose of the dietary fat content (compared to similar studies), and use of wild-type mice instead of those genetically predisposition to develop obesity, it is possible that the marginally detrimental effects observed during *K. pneumoniae* infection could be more pronounced under conditions of severe obesity or during prolonged infections.

Cholesterol metabolism is sensitive to infection and contributes to the host immune defence. Indeed, hypocholesteremia is as a hallmark of sepsis and is associated with increased disease severity and mortality. Hence, systemic levels of total cholesterol have been shown to be inversely related to mortality in ICU patients.^26^ Previous work has also identified that individuals with genetically elevated HDL and experience a reduced risk for a hospitalisation related to serious infections.^27^ However, these clinical observations demonstrate variabilities that challenge adequate lipid-modulating therapy as a lifesaving intervention in, for example, infection-susceptible obese patients or those with recurring infections. Divergent lipid metabolic baselines can underpin differences, but the impacts of diverse pathogens are poorly resolved. In C57BL/6 mice, infection with *Mycobacterium tuberculosis* has previously been shown to induce hypercholesteremia in mice ^28^, analogous to the response observed in mice infected with *K. pneumoniae* in our study. Further, simvastatin intervention minimally influenced serum cholesterol prior to infection, however upon infection with *Trypanosoma cruzi*, simvastatin dampened the hypercholesteremia response.^29^ We observed that *A. baumannii* infection caused a decrease in total serum cholesterol levels, despite the comparable bacterial burdens seen during *K. pneumoniae* infection. The divergent circulating cholesterol levels corroborate previous differences observed in the engagement of fatty acid and storage lipid homeostasis by these two pathogens in distinct animal models (*i.e.* breed and diet).^19,20,24^ By example, *A. baumannii* infection led to decreases in circulating fatty acids,^19^ whereas infection with *K. pneumoniae* significantly increased several fatty acids species in circulation and in the liver and.^20^ Although the roles of cholesterol, fatty acids and glycerolipids converges in various microenvironments, the mechanistic interconnectivity in the context of infection requires further study.

We identified a correlation between elevated circulating cholesterol levels and *K. pneumoniae* burden. However, these were perturbed in the simvastatin-treated animals, suggesting that launching an adequate lipid response during infection with this member of the Enterobacteriaceae, may support infection resistance. Transcription analyses of genes involved in hepatic lipid homeostasis also saw the most dramatic effects in this group. These observations align with the opposing impacts exerted by dietary lipid interventions on *A. baumannii* and *K. pneumoniae* disease outcomes in mice.^24^ Lipid mobilisation is key to combatting *K. pneumoniae* infection, as a diet with balanced lipids supports adequate lipid redistribution during infection. The redistribution of the dynamic lipid pool is compromised in animals on a diet rich in saturated fats (*i.e.* slow fat) or polyunsaturated fats (*i.e.* rapidly catabolised fat), with poorer animal outcomes as consequence. The marginal lipid accumulation in the liver following *K. pneumoniae* infection in the current study is therefore likely to be a result of the reduced lipid processing in animals on this high saturated fat base diet.^25^ The compounding dysregulation of lipid processing following statins intervention, interrogated via transcriptional profiling and lipid quantitation in the liver, may have led to worsened outcomes during *K. pneumoniae* infection. *K. pneumoniae* infected mice that received simvastatin, consistently showed phenotypes indicative of increased hepatic lipid storage. Lipid droplets in *K. pneumoniae* mice administered simvastatin showed significant accumulation compared to the untreated counterparts. Zonation of hepatic lipid droplets is expected to be most enriched in the periportal zones and decrease in the mid zonal region of the liver leading to the central vein.^30^ However, livers of *K. pneumoniae* infected mice did not show any pronounced zoning as is to be expected, and what we have previously observed in our previous murine *K. pneumoniae* infection model using the same strain as in the present work, SGH10. In addition, the expression profile of several hepatic transcripts show that lipid degradation and disposal pathways are compromised, suggesting that hepatic lipid droplet accumulation is a consequence and failure of infection and simvastatin intervention, rather than a host deference mechanism.

We assessed infection-induced liver damage morphologically, which revealed that although *A. baumannii-*infected mice presented higher expression of *IL-6* in the liver, the liver damage was not higher than that of *K. pneumoniae*-infected mice. A disconnect between this component of the immune response and liver damage was also apparent when comparing mice that were administered simvastatin or not. The lipid modulator resulted in significantly higher liver damage score, largely due to higher portal infiltration scores, but no change in *IL-6* expression compared to the no statin controls. Cholesterol efflux (*Abca1*) was upregulated in *A. baumannii* infection and downregulated in *K. pneumoniae* infection. This may be a means by which *A. baumannii*-infected mice mitigate inflammation, as previous work has shown that macrophage ABCA1 expression dampens inflammation via the reduction of MyD88-dependent Toll-like receptors reducing free cholesterol to lipid rafts.^31^ This finding also aligns with serum free cholesterol abundance decreasing upon *A. baumannii* infection, whereas the contrary is demonstrated during *K. pneumoniae* infection.

Although statins may be prescribed to individuals with highly diverse lipid baselines, there is an epidemiological correlation between saturated fat consumption/storage and statin prescription. Importantly, mouse models of statins intervention and infection have demonstrated that the lipid modulating drug only affected genetically obese mice and not the wild-type counterparts.^18^ These important findings from preclinical models provide some insight into the discrepancies in the efficacy of statins in septic patients. We propose that statins could negatively affect outcomes of hyperlipidaemic patients with an infection that necessitates mobilisation of lipids. The alternative lipid response to infection with *A. baumannii* remains difficult the delineate at this stage. Most animal models of host lipid responses to infection have relied on members of the Enterobacteriaceae,^20^ which includes *E. coli* and *K. pneumoniae*, but not *A. baumannii*. Also, *E. coli* lipo-polysaccharides can induce a host lipid response similar to that of the live pathogen. Considering *A. baumannii* produces lipo-oligosaccharides (*i.e.* the molecule without with highly immunogenic O-antigen), this may underpin the distinct lipid responses, but this requires further study.

This study identified an underexplored link between infection, hepatic lipid homeostatic and bile acid production. The effects of statins would be indirect, but worth interrogating, considering *K. pneumoniae* and possibly *A. baumannii*, have intestinal reservoirs.^32^ The microbiome’s ability to prevent the expansion of the pathogen’s population in the gut and their escape is likely to be influenced by bile acids, produced in the liver for secretion into the gut.^33^ Monitoring bile acid species in the blood and gut in future studies may provide insights into the significance of linking liver lipid homeostasis to the risk of developing systemic infections from a residing gut population.

Collectively, this work has solidified links between dyslipidaemia and infection, particularly in the form of hypercholesteremia and disease induced by *K. pneumoniae*. However, our work has concurrently provided mechanistic insights into the vastly distinct lipidomic responses to infection with *A. baumannii*. Blood lipid markers can support the clinical interpretation of lipid dysbiosis in the liver during infection with distinct pathogens, but this requires further work with more bacterial strains and in diverse infection models. Nevertheless, our work has supported efforts to provide clinicians with a robust foundation for personalised lipid-modulating therapies during infection. This is critical to human health, considering the concerning synergy between the antimicrobial resistance and obesity pandemics.

### Study limitations

A limitation of the experimental design is the two different routes of infection, intranasal for *A. baumannii* and intraperitoneal infection for *K. pneumoniae*, which represents a potential confounding factor when directly comparing responses between pathogens. However, direct comparison of the host lipid responses to intraperitoneally delivered *A. baumannii* or *K. pneumoniae* demonstrated divergence, consistent with those reported here.^24^ Another significant limitation is the single isolate representation per species. Although these strains each represent major global lineages of considerable clinical burden, the combination of the infection model, genetic diversity and distinct immune-triggering potentials compared to other strains of their respective species, means that extrapolation of our findings should be handled with caution. The simvastatin dose was determined using allometric scaling from a human dose and administered via drinking water. As individual water consumption was not monitored, simvastatin exposure was estimated based on expected water intake for C57BL/6 mice of comparable age. Hence, higher-dose treatment via injection or chow with a stronger class of statins could elicited different responses. Furthermore, total serum cholesterol in serum was reported rather than LDL and HDL, which fails to capture potential remodelling of the serum lipoprotein pool upon infection. Importantly, a pilot study identified sex specificity in hepatic fatty acid speciation and gene expression in responses to our simvastatin regime. Therefore, the all-female cohort of this study represents a limitation, and future work should aim to investigate these sex-based differences in lipid metabolism, which was outside the scope of the present study.

