## Supplementary materials for "The Impact of Simvastatin Intervention on Gram-negative Infections"

* **Corresponding author:** Bart Eijkelkamp. College of Science and Engineering, Flinders University, Adelaide, South Australia, 5042, Australia. Phone: +61-8-8201-7779. Email: bart.eijkelkamp@flinders.edu.au.

**Table S1:** Oligonucleotide sequences used for qRT-PCR.

| | **Sequence (5’ – 3’)** | **Tm (°C)** | **Product size (bp)** |
|---|---|---|---|
| *actb* | | | |
| Forward | TCCGGCACTACCGAGTTATC | 60.8 | 130 |
| Reverse | CCTTGATCCGGTGTAGCAGAT | 61.3 | |
| *Hmgcr* | | | |
| Forward | TGTTCACCGGCAACAACAAGA | 61.8 | 101 |
| Reverse | CCGCGTTATCGTCAGGATGA | 61.7 | |
| *Ldlr* | | | |
| Forward | TCAGACGAACAAGGCTGTCC | 62.7 | 116 |
| Reverse | CCATCTAGGCAATCTCGGTCTC | 61.8 | |
| *Srebf2* | | | |
| Forward | CAGGTGCAGACGGTACAGG | 62.0 | 168 |
| Reverse | CGTGGTCAACACAAGGGAATC | 61.2 | |
| *Abca1* | | | |
| Forward | GTTACGGCAGATCAAGCATCC | 61.1 | 103 |
| Reverse | TGGAAGGGACAAATTGTGCTG | 60.8 | |
| *Apoe* | | | |
| Forward | CTGACAGGATGCCTAGCCG | 61.9 | 107 |
| Reverse | CGCAGGTAATCCCAGAAGC | 60.2 | |
| *Cyp7a1* | | | |
| Forward | GGGATTGCTGTGGTAGTGAGC | 62.7 | 100 |
| Reverse | GGTATGGAATCAACCCGTTGTC | 60.9 | |

| | | | |
|---|---|---|---|
| *Npc1* | | | |
| Forward | TGTTTGGTATGGAGAGTGTGGA | 60.7 | 154 |
| Reverse | GTCACAGCAGAGACTGACATTG | 60.9 | |
| *lxra* | | | |
| Forward | CTCAATGCCTGATGTTTCTCCT | 60.0 | 150 |
| Reverse | TCCAACCCTATCCCTAAAGCAA | 60.9 | |
| *Nr0b2* | | | |
| Forward | TGGGTCCCAAGGAGTATGC | 62.3 | 132 |
| Reverse | GCTCCAAGACTTCACACAGTG | 60.0 | |
| *Pparα* | | | |
| Forward | AGAGCCCCATCTGTCCTCTC | 60.7 | 153 |
| Reverse | ACTGGTAGTCTGCAAAACCAAA | 60.8 | |
| *IL-6* | | | |
| Forward | CTGCAAGAGACTTCCATCCAG | 63.2 | 131 |
| Reverse | AGTGGTATAGACAGGTCTGTTGG | 63.8 | |

**A**

| Calculated Fatty Acid Composition as Fed | |
| --- | --- |
| Saturated Fats C12:0 or less | 1.70% |
| Myristic Acid 14:0 | 2.50% |
| Palmitic Acid 16:0 | 6.90% |
| Stearic Acid 18:0 | 2.30% |
| Palmitoleic Acid 16:1 | 0.21% |
| Oleic Acid 18:1 | 5.50% |
| Gadoleic Acid 20:1 | No data |
| Linoleic Acid 18:2 n6 | 0.21% |
| a Linolenic Acid 18:3 n3 | 0.17% |
| Arachidonic Acid 20:4 n6 | Trace |
| Total n3 | 0.35% |
| Total n6 | 0.25% |
| Cholesterol | 1.50% |
| Total Monounsaturated Fats | 5.90% |
| Total Polyunsaturated Fats | 0.60% |
| Total Saturated Fats | 13.60% |

**B**

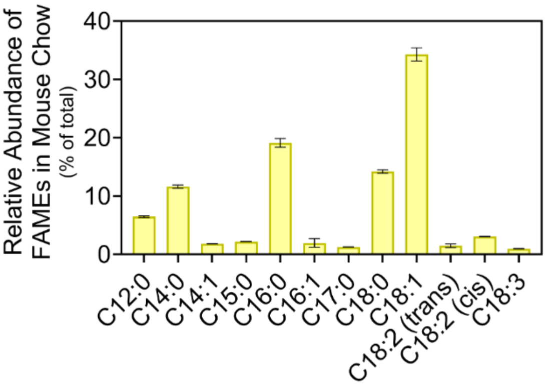



**Figure S1: (A)** The fatty acid composition of the diet containing 1.5% cholesterol and 21% Ghee as defined by Specialty Feeds (Western Australia). (**B)** The relative abundance of fatty acids in the high cholesterol and fat mouse chow ascertained via GC-MS.

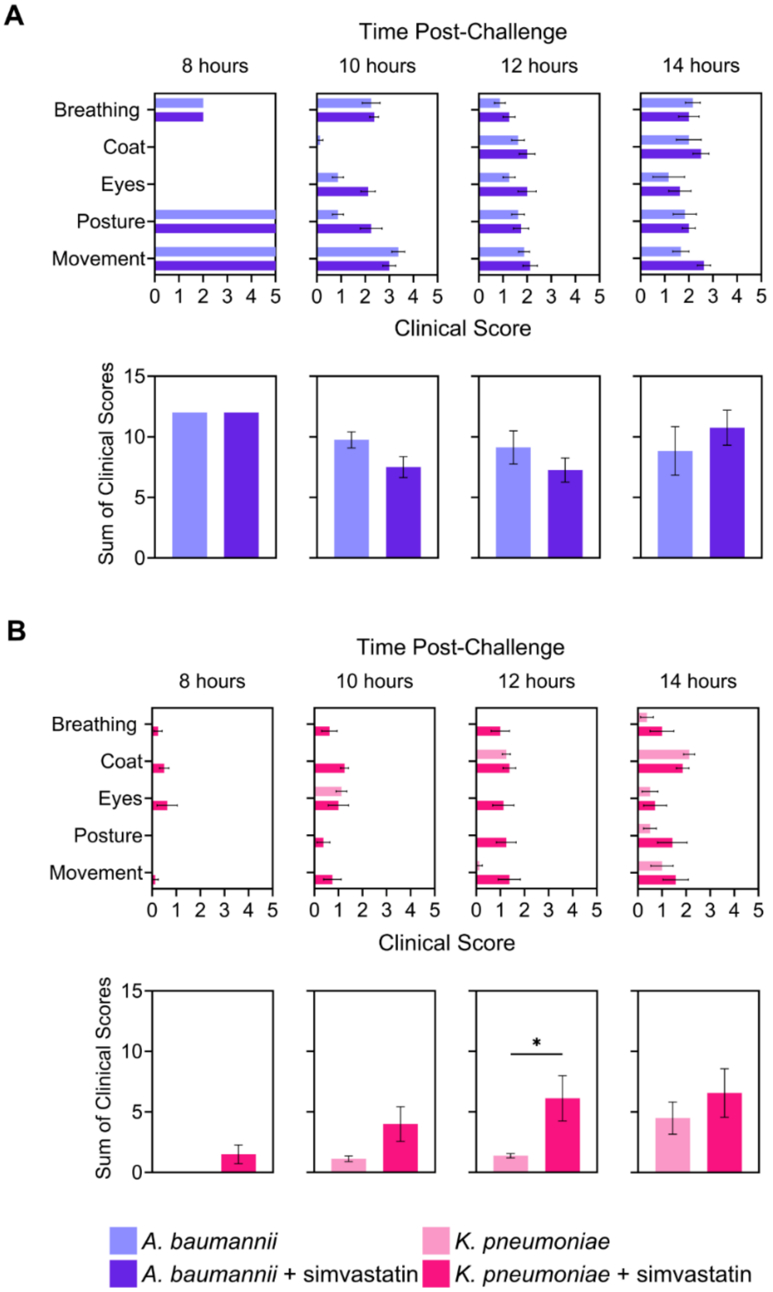


**Figure S2:** Clinical scores for mice infected with **(A)** *A. baumannii* and **(B)** *K. pneumoniae*. Mice were blinded and scored 0-5 on clinical parameters including breathing, coat, eyes, posture and movement every two hours, eight hours after administering the infecting pathogen.

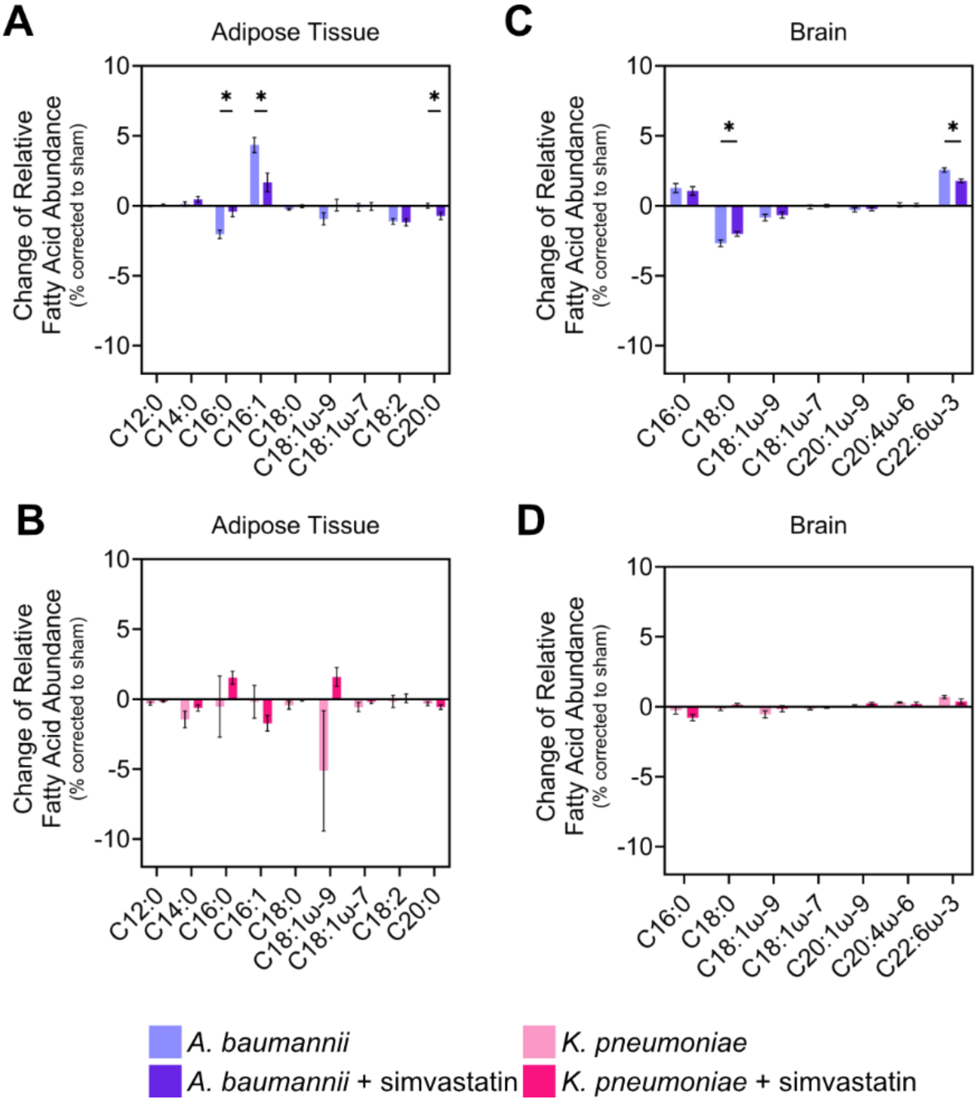


**Figure S3: Lipid and fatty acids changes upon infection with *A. baumannii* or *K. pneumoniae* in adipose tissue and the brain.** The relative abundance of fatty acids extracted from the adipose tissue **(A)** *A. baumannii* or **(B)** *K. pneumoniae* infected mice. The relative abundance of fatty acids extracted from the brain **(A)** *A. baumannii* or **(B)** *K. pneumoniae* infected mice. Data are representative of at least seven biological replicates. Data are representative of the mean (±SEM). Statistical analyses were performed using multiple unpaired t-tests (* = $p < 0.05$).

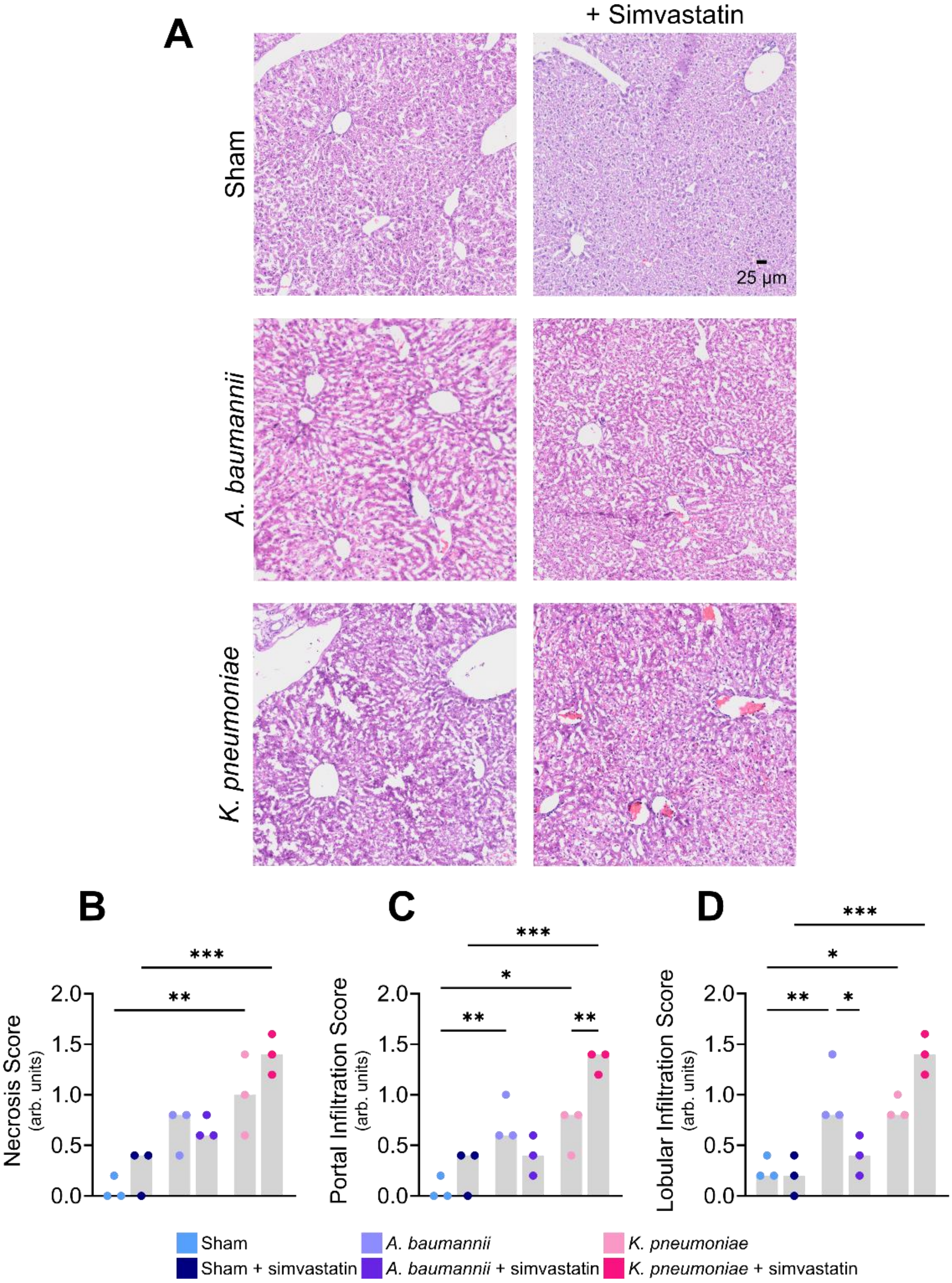


**Figure S4:** Liver injury scores of **(A)** Liver sections (5 µm) stained with hematoxylin and eosin. Liver injury scores for **(B)** necrosis, **(C)** portal infiltration and **(D)** lobular infiltration. Statistical analyses were performed using a one-way ANOVA with Sidak post hoc test. * = $p < 0.05$; ** = $p < 0.01$ and *** = $p < 0.001$. The data present the mean of three biological replicates.
